# Extracellular vesicles from cells carrying distinct defective HIV-1 proviruses act together to induce pro-inflammatory cytokines in primary CD4+ T cells

**DOI:** 10.64898/2026.11.27.769770

**Authors:** Hongyan Sui, John G. Bernbaum, Rosana Wiscovitch-Russo, Tomozumi Imamichi

## Abstract

More than 95% of proviruses in people living with HIV-1 (PLWH) on antiretroviral therapy are defective and have long been considered biologically irrelevant. Whether particles released from cells carrying defective proviruses affect immune cells is unknown. We studied three H9-derived cell clones carrying an intact provirus (H9-FI), a full-length provirus with a 1-bp insertion in RT (H9-FD), or a provirus with a 2.4-kb deletion spanning gp41 and nef (H9-SD). H9-FD cells formed syncytia with MT-2 cells and released predominantly immature virus-like particles containing unprocessed Gag p55. H9-SD cells released no detectable virus-like particles or viral proteins. Extracellular vesicle (EV) preparations from H9-FD or H9-SD cells alone did not increase cytokine secretion by primary human CD4+ T cells, but a mixture of H9-FD and SD EVs at the same total particle dose induced multiple proinflammatory cytokines, such as IFN-γ, IL-2, IL-4, IL-5, IL-10, IL-15, IL-17A, IP-10, sCD137 and TNF-α. Defective HIV-1 proviruses are therefore not immunologically silent, and EVs from distinct defective proviruses can act together to drive a broad pro-inflammatory T cell response.

## Introduction

Antiretroviral therapy suppresses HIV-1 replication but does not eradicate the virus. The proviral reservoir is dominated by defective genomes, which make up more than 95% of proviruses in PLWH on therapy (1, 2). Defective proviruses were long regarded as irrelevant because they cannot produce infectious viruses, but some are transcribed, express viral proteins and are recognized by T cells (3, 4). PLWH on suppressive therapy often show persistent immune activation that is linked to non-AIDS comorbidities, and its source is not fully explained (5-7). Here we asked whether extracellular vesicles (EVs) from cells carrying defective proviruses stimulate primary CD4+ T cells.

## Results and Discussion

### Defective proviral clones differ in fusion activity and particle release

We used clonal H9 lines derived from H9MN cultures (4) (Table S1): H9-FI (intact provirus), H9-FD (full-length provirus with a 1-bp insertion in RT) and H9-SD (6.6-kb provirus with a 2.4-kb deletion spanning gp41 and nef). H9-ATCC cells were the negative control. In co-culture with a T cell line, MT-2 cells, H9-FD cells induced syncytia at days 2 and 3 which is similar to H9-FI cells, whereas H9-SD cells did not, resembling the negative control H9-ATCC cells (Fig. 1A). By TEM, H9-FI cells showed mainly mature particles (80%), with 5% of particles at the budding stage; H9-FD cells showed budding (50%) and immature (40%) particles, with 10% mature; and no lentiviral particles were seen in H9-ATCC or H9-SD cells (Fig. 1B). SEM showed numerous small, spherical particles budding directly from the surface of H9-FI and H9-FD cells but not on H9-ATCC or H9-SD cells (Fig. 1C).

**Figure 1.**
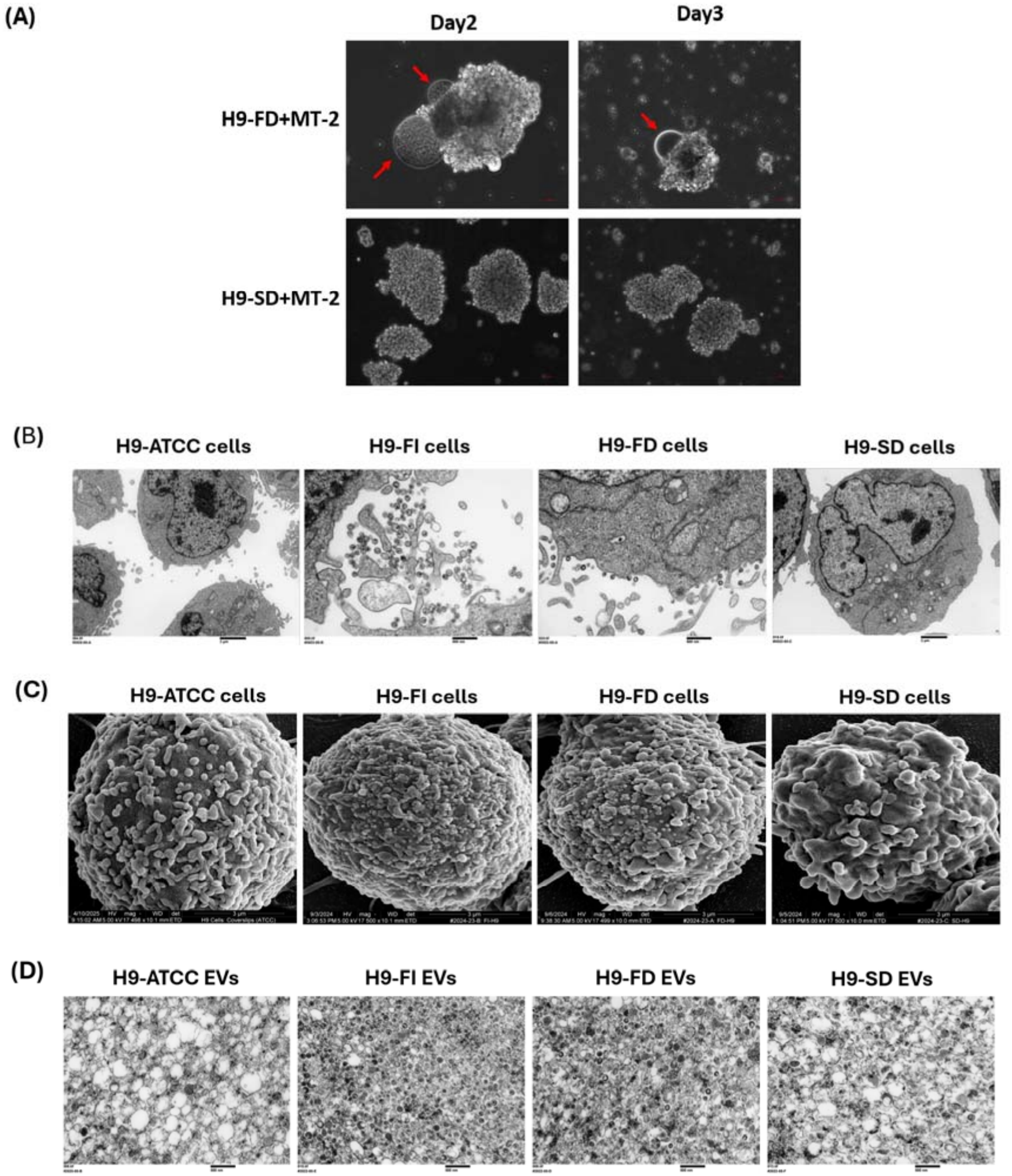
Characterization of cells carrying defective HIV-1 proviruses and their EV preparations. (A) Representative light microscopy images of H9-FD and H9-SD cells cocultured with MT-2 cells on days 2 and 3. Red arrows indicate syncytia. Scale bar, 100 µm. (B) Transmission electron microscopy images of H9-ATCC, H9-FI, H9-FD, and H9-SD cells. Lower-magnification images show larger cellular areas in H9-ATCC and H9-SD cells, in which no virus-like particles were observed. Higher-magnification images show particle release from H9-FI and H9-FD cells. Scale bars, 2 µm, 500 nm, 600 nm, and 2 µm, respectively. (C) Scanning electron microscopy images showing the surface morphology of the corresponding cell groups. Scale bar, 3 µm. (D) Transmission electron microscopy images of extracellular vesicle preparations obtained from culture supernatants by differential ultracentrifugation. Scale bar, 500 nm. Images are representative of at least three independent experiments

Western blots of cell lysates (Fig. S1A) showed that H9-FI cells expressed processed Gag, Env, RT, protease, integrase and Nef, whereas H9-FD cells expressed Gag p55 and Env gp160 and little Nef, but no p24, p17, RT, protease or integrase. H9-SD cells had no detectable viral protein in our blots; a low level of p24 Gag was reported previously (4), which may reflect differences in antibody sensitivity.

### Defective-provirus-bearing cells released morphologically distinct extracellular vesicles

TEM revealed a marked difference in the particle maturation profiles of H9-FI- and H9-FD cells-derived preparations (Fig. 1D). Approximately 90% of classified H9-FI-derived particles exhibited mature morphology and 10% exhibited immature morphology. Conversely, approximately 90–95% of classified H9-FD-derived particles exhibited immature morphology, whereas 5–10% exhibited mature morphology. No unequivocal lentivirus-like particles were observed in the examined H9-ATCC- or H9-SD-derived preparations. By Western blot, H9-FI EVs contained all the viral proteins tested, H9-FD EVs contained only Gag p55, and H9-SD and H9-ATCC EVs had none (Fig. S1B).

### A combination of H9-FD and H9-SD EVs, but neither alone, induces pro-inflammatory cytokines

Primary human CD4+ T cells were incubated for 24 h with EVs at 10 particles per cell, and 32 cytokines and effector molecules were measured in the supernatants (Fig. 2A); the 20 with detectable levels in at least one condition are shown in Fig. 2B. H9-FD EVs alone and H9-SD EVs alone did not raise cytokine levels above the unstimulated or H9-ATCC EV controls (Fig. 2B). A mixture of H9-FD and H9-SD EVs, given at 5 + 5 particles per cell so that the total dose was unchanged, induced multiple proinflammatory cytokines, such as IFN-γ, IL-2, IL-4, IL-5, IL-10, IL-15, IL-17A, IP-10, sCD137 and TNF-α, which were absent or very low in all other conditions, and also IL-6 (Fig. 2B). MIP-1β, MCP-1, IL-7 and perforin were present at baseline or after H9-ATCC EV treatment and were not counted as induced.

**Figure 2.**
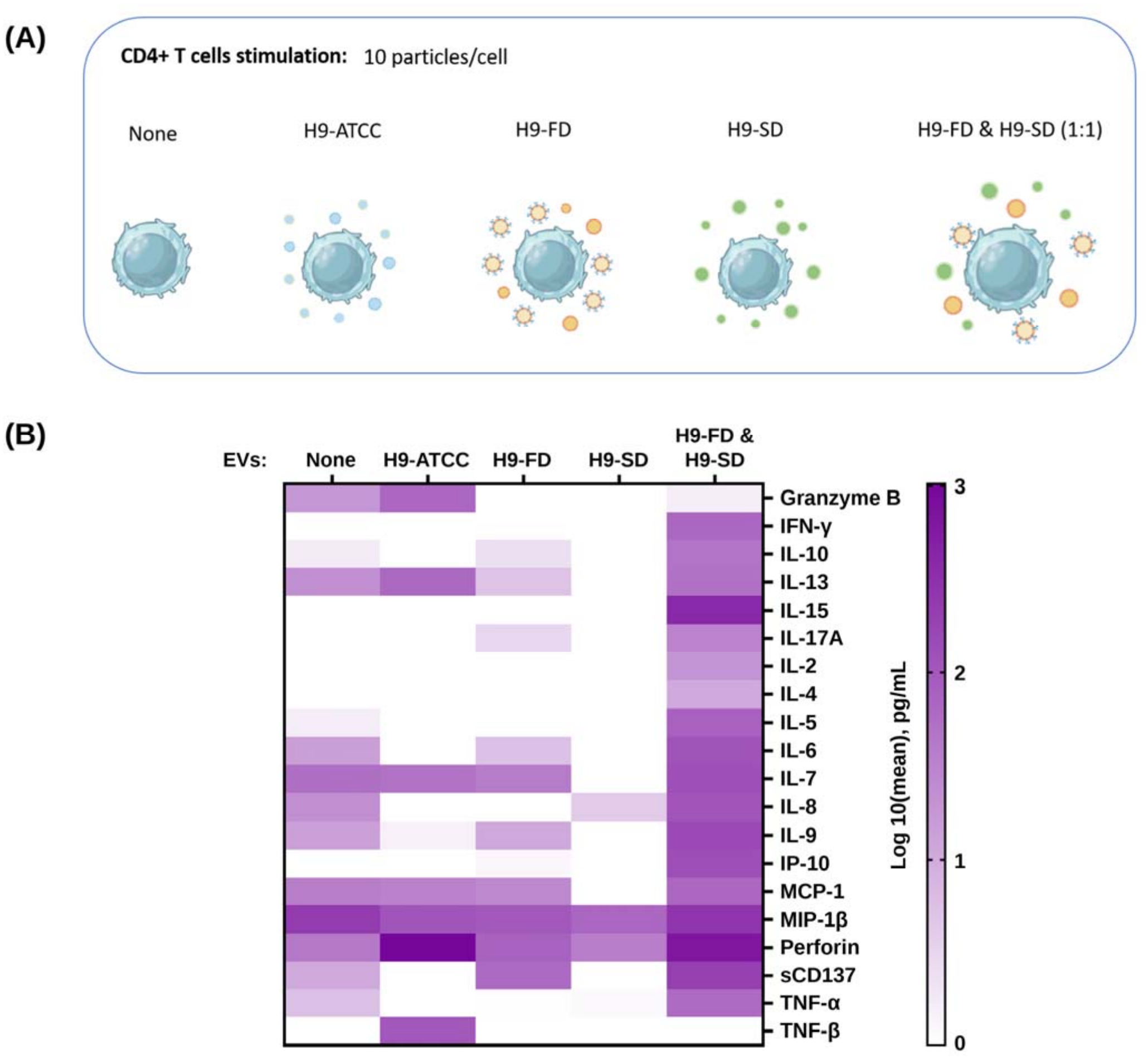
Cytokine induction in primary CD4+ T cells by a combination of FD and SD EVs. (A) Schematic of experimental design. Cells were left untreated (None) or exposed to extracellular vesicle preparations derived from H9-ATCC, H9-FD, or H9-SD cells, or a 1:1 mixture of H9-FD- and H9-SD-derived preparations. All treated groups received a total dose of 10 particles per cell; the mixture contained equal particle numbers from each source. (B) Heatmap showing concentrations of the indicated secreted immune mediators measured by CodePlex secretum profiling after 24 h of exposure. Color intensity represents log□□ -transformed mean concentrations expressed in pg/mL, with darker purple indicating higher concentrations. White cells indicate undetected analytes. Data represent three independent donors.

To our knowledge, this synergy between EVs derived from distinct defective proviruses has not been previously described. The induced cytokines span Th1-, Th2-, and Th17-type responses, indicating a broad T-cell activation (8-10). Notably, the two EV sources appear to provide distinct functional contributions: while H9-FD EVs carry immature virus-like particles containing unprocessed Gag, none of the viral proteins detected in H9-SD EVs account for their synergistic effect. Consequently, the active component in H9-SD EVs may consist of non-protein cargo, such as viral or host RNA, and host proteins, or unprobed viral proteins (e.g., Tat, Rev, Vpr, or Vif) (11, 12). Investigating innate immune sensing via the TLR, RIG-I, or cGAS-STING pathways represents a key next step to elucidate the mechanisms driving this inflammatory cytokine induction (12-14).

### Limitations and implications

Several limitations of this study should be noted, including the use of clonal cell lines, a single dose and time point, and ultracentrifugation pellets containing both VLPs and EVs. Furthermore, the specific stimulatory cargo and underlying signaling mechanisms remain undefined, and we therefore present these findings as an initial observation warranting follow-up. Nevertheless, because the majority of proviruses in PLWH on cART are defective and distinct defective genomes frequently coexist within the same individual, EVs shed from these cells may contribute to the persistent immune activation observed during suppressive therapy. Evaluating EVs isolated from the plasma of PLWH, identifying the active stimulatory cargo, and defining the relevant signaling pathways warrant further investigation.

## Conclusions

EVs from cells carrying two different defective HIV-1 proviruses induce a broad pro-inflammatory cytokine response in primary CD4+ T cells when combined, but not when given alone. Defective proviruses are therefore not immunologically silent, and EV-mediated stimulation is a candidate contributor to chronic immune activation in PLWH on cART.

## Materials and Methods

### Cells

H9-FI, H9-FD and H9-SD clonal cells were derived from H9MN cultures (4). H9-ATCC cells (ATCC) were the negative control. H9-derived and MT-2 (ATCC) cells were grown in RPMI 1640 with 10% EV-depleted FBS, 25 mM HEPES and 5 µg/mL gentamicin. For syncytium formation, H9-derived clones were co-cultured 1:1 with MT-2 cells and imaged by brightfield microscopy at days 2 and 3.

### EV isolation

Culture supernatants were cleared by sequential centrifugation, and EVs were pelleted by ultracentrifugation and washed in PBS as described previously (15, 16), as shown in Fig. S2. Particles were quantified by EXOCET exosome quantitation kit (System Biosciences).

### Electron microscopy

For TEM, cell and EV pellets were fixed in 2.5% glutaraldehyde in 0.1 M Millonig’s phosphate buffer, post-fixed in 1% osmium tetroxide, stained en bloc with 2% uranyl acetate, embedded in Spurr resin, sectioned at 70–80 nm, stained with lead citrate and imaged at 80 kV on an FEI Tecnai Spirit Twin. For SEM, cells on Thermanox coverslips were fixed and post-fixed the same way, dehydrated in ethanol, critical-point dried, coated with 8 nm iridium and imaged at 5 kV on an FEI Quanta 3D FEG. Particles were classed as budding, immature or mature by morphology. Full protocols are in the supplemental materials and methods.

### Western blotting

Cell lysates (30 µg) and EV lysates (6 µg) were resolved by SDS-PAGE and probed for HIV-1 Gag (Abcam, ab63917), Env (Abcam, ab21179), RT (Abcam, ab63911), protease (Abcam, ab211627), integrase (Abcam, ab66645), and Nef (Abcam, ab63918), anti-Ku70 (cell signaling, S4588) was the loading control for cell lysate samples and Alix (Abcam, ab117600) was set as the EV loading control.

### T cell stimulation and cytokines

CD4+ T cells were isolated from the CD14− PBMC fraction with CD4 MicroBeads (Miltenyi Biotec) and used as resting cells in RPMI 1640 with 10% EV-depleted FBS, 25 mM HEPES and 5 µg/mL gentamicin. Cells were incubated for 24 h with EVs (10 particles per cell; for combined EVs from H9-FD and H9-SD at 5 + 5 particles/cell).

Supernatant cytokines were measured with the IsoPlexis CodePlex Human Adaptive Immune panels (32 analytes: Granzyme B, IFN-γ, MIP-1α, perforin, TNF-α, TNF-β, GM-CSF, IL-2, IL-5, IL-7, IL-8, IL-9, IL-12, IL-15, IL-21, CCL11, IP-10, MIP-1β, RANTES, IL-4, IL-10, IL-13, IL-22, TGF-β1, sCD137, sCD40L, IL-1β, IL-6, IL-17A, IL-17F, MCP-1, MCP-4) (Bruker Cellular Analysis) as previously described (17). Analytes with detectable levels in at least one condition (n = 20) are shown in Fig. 2B; the other 12 were not detected in any condition.

## Acknowledgments

The authors sincerely thank Dr. Veronique Nussenblatt for her support of this project. The authors also thank Dr. Hiromi Imamichi (NIAID) for generously providing H9MN derived HIV-1 provirus clones: H9-FI, H9-FD and H9-SD.

The content of this publication does not necessarily reflect the views or policies of the Department of Health and Human Services, nor does mentioning trade names, commercial products, or organizations imply endorsement by the U.S. Government. This project has been funded in whole or in part with federal funds from the National Cancer Institute, National Institutes of Health, under Contract No.75N91025F00012. This research was supported (in part) by the National Institute of Allergy and Infectious Diseases.

## Supplementary Information

**Figure S1.**
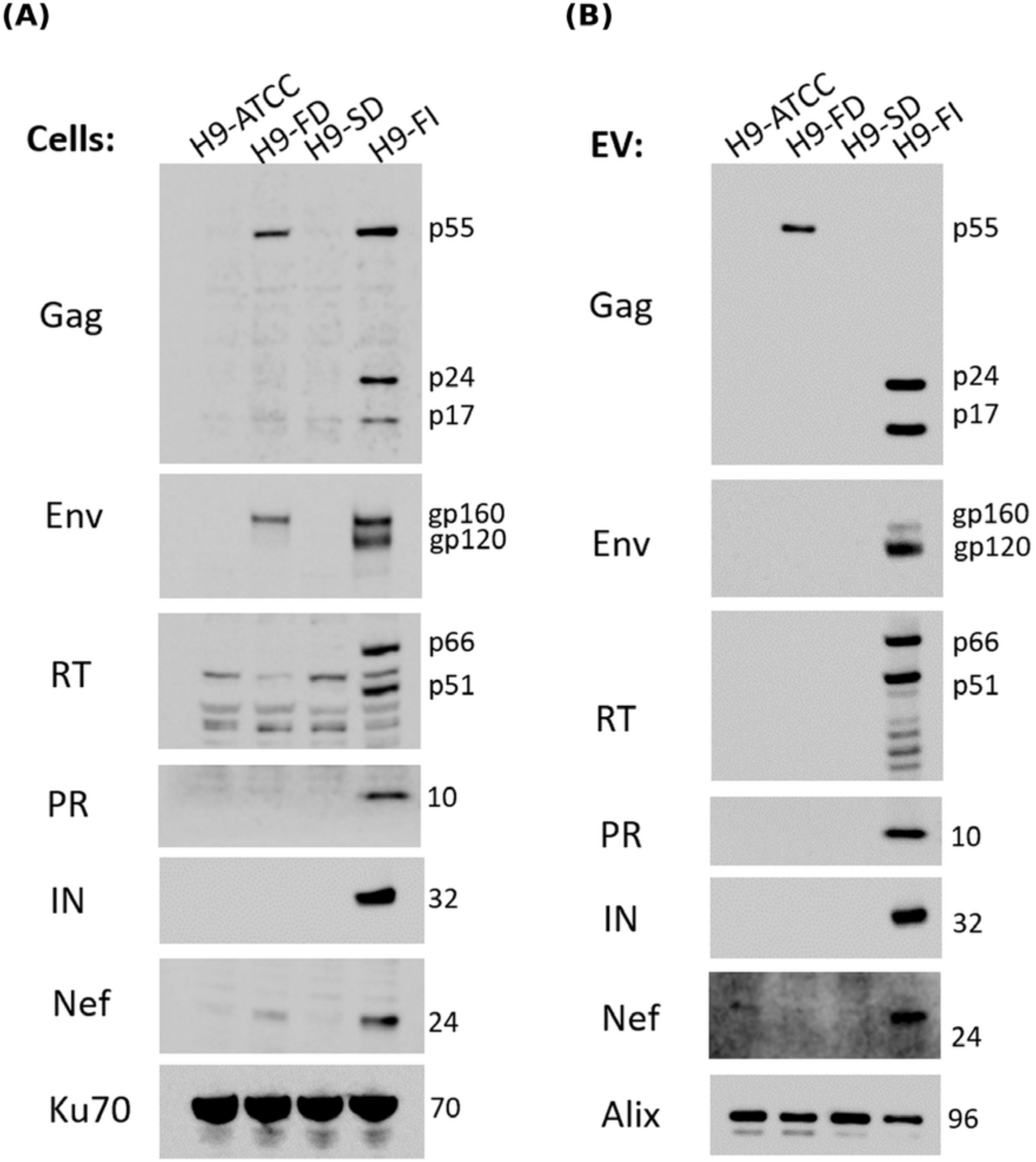
HIV-1 protein analysis in HIV provirus cell clones and H9-derived cell clone–secreted EVs. (A) Western blot analysis of whole-cell lysates (30 µg/lane) for HIV-1 Gag, Env, reverse transcriptase (RT), protease (PR), integrase (IN), and Nef, with Ku70 serving as a cellular loading control. (B) Western blot analysis of extracellular vesicle (EV) lysates for the same viral proteins shown in panel A, with Alix serving as an EV marker/loading control.

**Figure S2.**
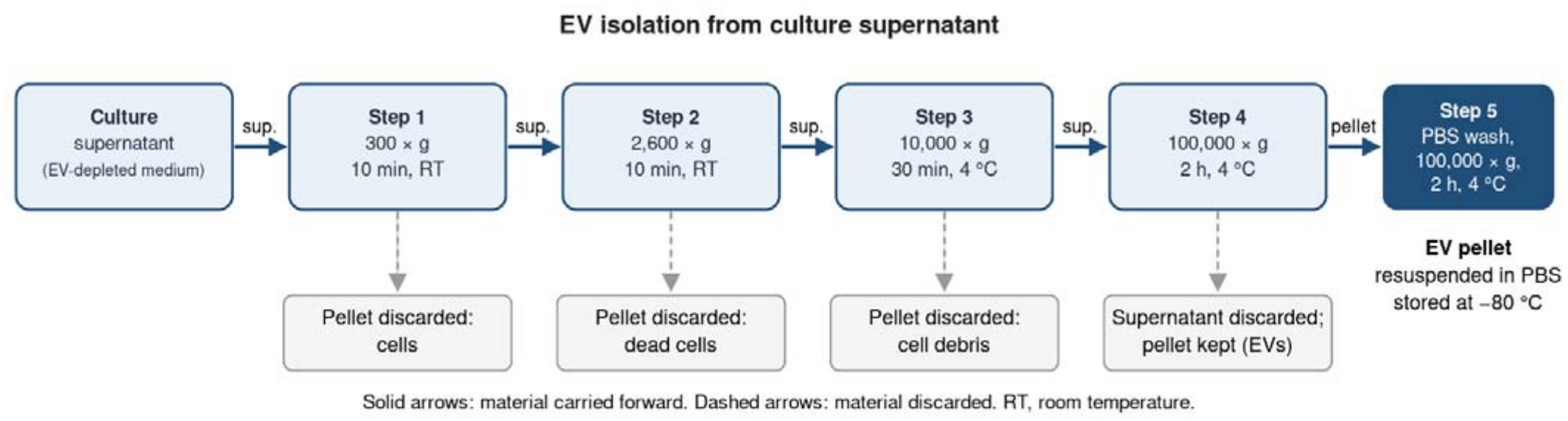
Procedure for isolating EVs from culture supernatants. Supernatants from cells grown in EV-depleted medium were cleared by sequential centrifugation at 300 × g for 10 min, 2,600 × g for 10 min (to remove dead cells) and 10,000 × g for 30 min (to remove cell debris). The cleared supernatant was centrifuged at 100,000 × g for 2 h to pellet EVs, and the pellet was washed with PBS and centrifuged again at 100,000 × g for 2 h. The final EV pellet was resuspended in PBS and stored at −80 °C. Solid arrows show material carried forward; dashed arrows show material discarded (15).

**Table S1.** Proviral clones used in this study.

| **Clone** | **Provirus** | **Size** | **Defect** | **Integration site** |
|---|---|---|---|---|
| H9-FI | Full-length, intact | 8.9 kb | None | 1p21.3, intergenic |
| H9-FD | Full-length, defective | 8.9 kb | 1-bp frameshift insertion in RT (HXB2 position 3204) | 3q21.1, KPNA1 intron (−) |
| H9-SD | Short, defective | 6.6 kb | 2.4-kb internal deletion affecting gp41 and nef | 19q13.3, RSPH6A intron (+) |
| H9-ATCC | None (negative control) | NA | NA | NA |

Genome and integration-site information is from Imamichi et al. (4). (−) and (+) indicate the orientation of the provirus relative to the host gene.

## Supplementary Materials and Methods

### Transmission electron microscopy (TEM)

After cell and virus collection, samples were preserved and inactivated in 2.5% glutaraldehyde (Electron Microscopy Sciences, Hatfield, PA, USA) in 0.1 M Millonig’s sodium phosphate buffer (Tousimis Research, Rockville, MD, USA). After 24 h of fixation, samples were washed in the same buffer and incubated for 2 h in 1.0% osmium tetroxide (Electron Microscopy Sciences). After washes in ultrapure water (Gibco, Billings, MT, USA) and en bloc staining with 2.0% uranyl acetate (Ted Pella, Redding, CA, USA), samples were dehydrated in increasing concentrations of ethanol (50%, 70%, 90% and 100%, 20 min each). After a brief rinse in propylene oxide (Electron Microscopy Sciences), samples were infiltrated and embedded in Spurr low-viscosity resin (Electron Microscopy Sciences). After polymerization for 72 h at 65 °C, ultrathin sections (70–80 nm) were cut with a Leica EM UC7 ultramicrotome (Leica Microsystems, Deerfield, IL, USA) and mounted on 150-mesh copper grids. Grids were post-stained with Reynolds’ lead citrate and examined on an FEI Tecnai Spirit Twin transmission electron microscope (Thermo Fisher Scientific, Waltham, MA, USA) operating at 80 kV. Digital micrographs were collected with an AMT Nanosprint12 12-megapixel CMOS side-mounted camera (Woburn, MA, USA).

### Scanning electron microscopy (SEM)

Attached cells grown on Thermanox coverslips (Electron Microscopy Sciences) were preserved and inactivated in 2.5% glutaraldehyde in 0.1 M Millonig’s sodium phosphate buffer. After 24 h of fixation, cells were washed in the same buffer and incubated for 2 h in 1.0% osmium tetroxide. After washes in ultrapure water, samples were dehydrated in increasing concentrations of ethanol (50%, 70% and 90%, 30 min each) and then overnight in 100% ethanol. The next morning, coverslips were rinsed in 100% ethanol and critical-point dried with CO□ in a Leica EM CPD300 (Leica Microsystems). Coverslips were attached to 12.7-mm pin stub mounts with carbon adhesive tabs (Electron Microscopy Sciences) and coated with 8.0 nm of iridium in a Leica EM SCD050 sputter coater (Leica Microsystems). Samples were imaged on an FEI Quanta 3D FEG scanning electron microscope (Thermo Fisher Scientific) at 5.0 kV with the FEI Quanta IR-CCD chamber camera.

### Particle classification

Particles were classed as budding, immature or mature by morphology. Budding: a particle still attached to the cell membrane with a visible crescent or dome of Gag under the membrane. Immature: a free particle with a ring or crescent of electron-dense material along the inside of the membrane and a pale center. Mature: a free particle with a condensed, electron-dense core, often cone-shaped. Not all cells carried particles. Of the cells examined, approximately 25–30% of the H9-FI cells and 15% of the H9-FD cells showed surface particles by SEM, and approximately 30% of the H9-FI cells and 25% of H9-FD cells showed particles by TEM.

